# UTR-CoMap: context-aware joint modeling of translation and stability for rational mRNA design

**DOI:** 10.64898/2026.12.24.776540

**Authors:** Shifu Luo, Jiaxin Cai, Songming Zhang, Ying Shi, Peng Hui, Shuquan Su, Ning-Yi Shao, Yi Pan, Jinyan Li

## Abstract

Designing mRNA vaccines and therapeutics requires balancing translation and RNA stability, yet identifying untranslated regions (UTRs) that support both properties within a given coding context remains challenging. Existing computational models typically decouple translation from stability or rely on single-modality data, limiting their generalizability. Here, we introduce UTR-CoMap, a unified deep learning framework that integrates endogenous transcriptomics with synthetic reporter assays to jointly model ribosome load, translation efficiency, and mRNA half-life. Joint learning improves translation efficiency prediction in 94% (73/78) of human and 99% (67/68) of mouse cellular contexts, while synthetic supervision primarily enhances mRNA half-life prediction. On independent synthetic constructs, UTR-CoMap outperforms existing baselines in both translation and half-life prediction following readout adaptation, supporting its transferability to both individual and combined UTR variants within fixed coding backgrounds. To enable actionable therapeutic design, we establish a conditional generative and multi-context screening pipeline that optimizes 5′UTRs tailored to specific antigen coding sequences, a strategy validated by the high prioritization of clinically established BNT162b2 and mRNA-1273 5′UTRs. Prioritized candidates exhibit distinct compositional preferences and substantial sequence diversity, with several local sequence features supported by independent experimental studies. Overall, UTR-CoMap bridges multi-phenotypic data integration with context-aware generative design, offering a rational, scalable foundation to accelerate mRNA vaccine development prior to experimental validation.

## INTRODUCTION

Messenger RNA (mRNA) provides a programmable platform for expressing therapeutic proteins and vaccine antigens. The widespread use of mRNA vaccines against SARS-CoV-2 established their practical value for infectious disease prevention, while clinical studies of individualized cancer vaccines have reported neoantigen-specific T-cell responses and their long-term persistence^1–4^. Rapid sequence design, flexible antigen encoding and scalable cell-free manufacturing further make this platform attractive for vaccine development^5^.

Despite these advantages, antigen production depends on translation efficiency and intracellular RNA stability, making transcript optimization an important engineering challenge^6^. Once an antigen coding sequence (CDS) is fixed, untranslated regions (UTRs) offer a primary lever to tune transcript performance without altering protein identity. Yet UTR regulatory activity is inherently context-dependent, shaped by sequence and structural interactions spanning the 5′UTR, CDS, and 3′UTR^7,8^. The vast combinatorial space of UTR sequences and coding backgrounds makes exhaustive experimental screening impractical, creating a need for computational approaches that jointly evaluate translation and stability within the intended transcript context.

Existing sequence-to-function models have advanced the prediction of mRNA phenotypes using both synthetic reporter screens and endogenous transcript measurements. For example, Optimus 5-Prime learned relationships between 5′UTR sequences and mean ribosome load (MRL) from large synthetic reporter libraries, enabling the design of sequences with specified ribosome-loading levels^9^. Similarly, models trained on endogenous measurements, including RiboNN for translation efficiency (TE) and Saluki for mRNA half-life (HL), have demonstrated the predictive value of transcript sequence for natural phenotypes^10,11^. However, whether integrating endogenous and synthetic measurements can improve the joint prediction of translation and stability in diverse sequence contexts remains insufficiently explored.

Integrating these sources presents both an opportunity and a modeling challenge. Endogenous transcripts provide diverse physiological sequence contexts, whereas synthetic libraries offer extensive UTR variation under controlled reporter conditions^9,10^. However, MRL, TE, and HL represent distinct experimental readouts with uneven coverage across studies and cellular contexts. Directly pooling these measurements may obscure phenotype-specific information and confound biological variation with assay-specific effects. Previous studies in regulatory genomics and RNA translation prediction have demonstrated the utility of shared sequence representations coupled with task-specific readouts for integrating heterogeneous experimental data^12,13^. We hypothesized that this strategy could leverage complementary information from endogenous and synthetic data to improve the joint prediction of translation and stability.

Here, we introduce UTR-CoMap, a multi-source, multi-task deep learning framework that integrates endogenous transcript measurements with synthetic reporter data for the joint prediction of mRNA translation and stability. UTR-CoMap couples shared sequence encoding with explicit cross-region interactions between the 5′UTR, CDS, and 3′UTR, while maintaining distinct prediction heads for TE, MRL, and HL. We systematically dissect the gains from multi-task learning and cross-source data integration, and evaluate generalization on external RNA constructs covering UTR variants within fixed CDS or fixed CDS–3′UTR backgrounds via readout adaptation and frozen-representation transfer. Finally, we integrate UTR-CoMap into a conditional generative and multi-background screening workflow that prioritizes 5′UTRs tailored to specific antigen coding sequences, consistent with the high scoring of clinically established BNT162b2 and mRNA-1273 sequences.

Together, UTR-CoMap connects multi-source phenotype prediction with context-aware generative design, providing a computational framework for rational mRNA engineering and vaccine development.

## RESULTS

### Joint modeling of translation and stability across natural and synthetic sequence contexts

To capture complementary sequence features associated with translation and stability, we integrated endogenous transcript measurements and synthetic reporter data for joint training of UTR-CoMap (**Fig. 1a**). Following quality control, the endogenous dataset comprised 10,348 human and 10,869 mouse transcripts, retaining complete 5′UTR, CDS, and 3′UTR sequences alongside matched or partial TE and HL measurements^10,11^. To account for experimental heterogeneity, we retained observations separately by study and cellular context and explicitly masked missing labels during loss computation, allowing partially annotated transcripts to contribute to model training without label imputation.

**Fig. 1.**
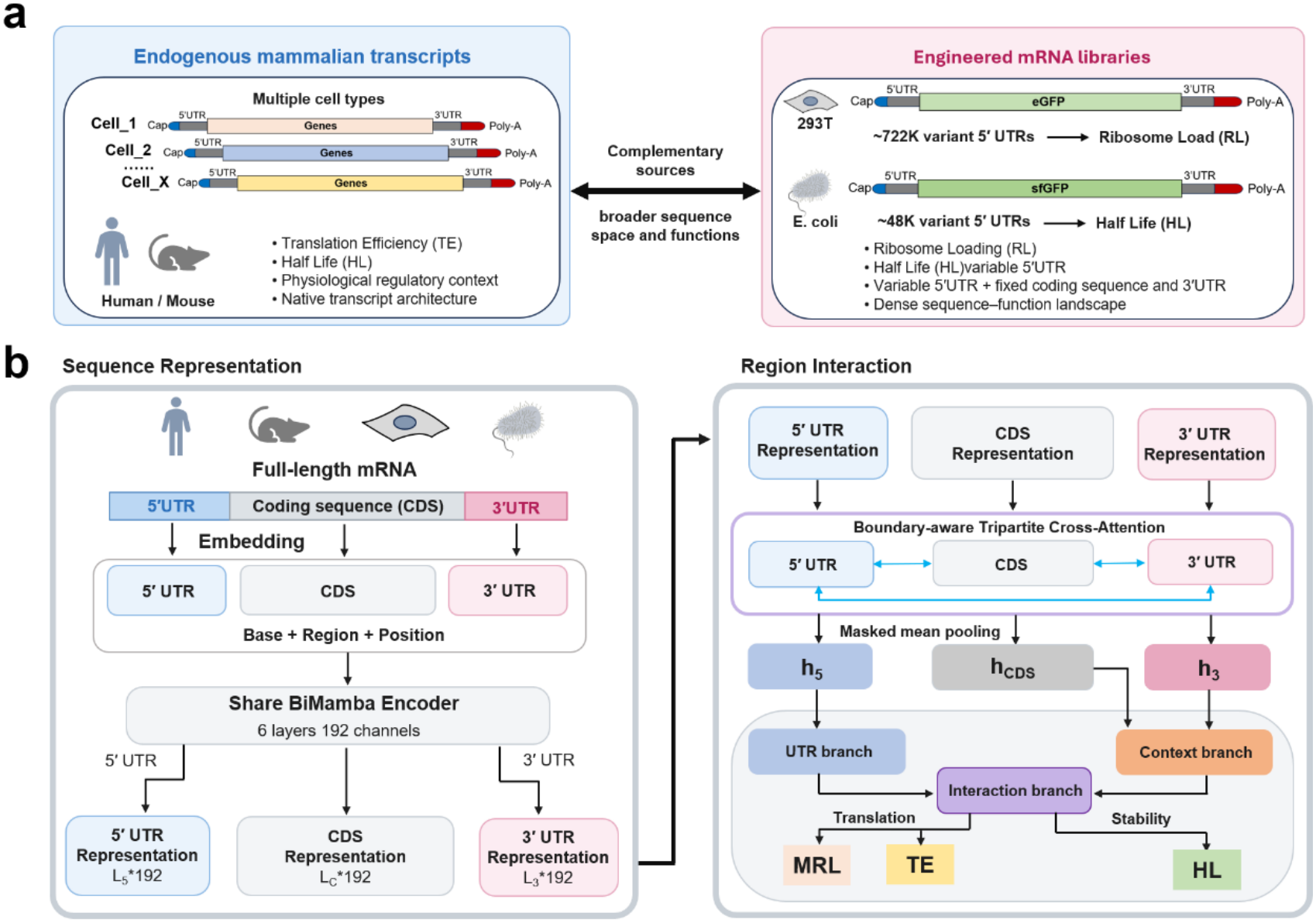
Overview of UTR-CoMap. **a,** Integration of human and mouse transcript measurements, synthetic eGFP reporter libraries and auxiliary bacterial half-life data for joint modeling of translation and stability. **b,** Model architecture. A shared bidirectional Mamba encoder generates representations of the 5′UTR, CDS and 3′UTR. Boundary-aware Tripartite Cross-Attention integrates information between regions and near translation initiation and termination boundaries. Pooled representations are combined through UTR, context and interaction branches to predict translation efficiency (TE), ribosome load (MRL) and half-life (HL).

Alongside these endogenous transcripts, we incorporated 722,065 quality-controlled records from four enhanced green fluorescent protein (eGFP) reporter libraries spanning unmodified, designed, and variable-length 5′UTRs profiled by MRL^9^. For each synthetic variant, we reconstructed its full construct sequence, including the constant upstream leader, complete reporter CDS, and downstream flanking region, so that UTRs were evaluated within their exact experimental background. In addition, we incorporated 48,598 bacterial mRNA half-life records as auxiliary supervision through within-experiment pairwise ranking, allowing the model to learn relative stability information without imposing a common measurement scale on bacterial and mammalian half-lives^14^.

To capture cross-region regulatory dependencies while preserving nucleotide-level resolution, we designed UTR-CoMap around a shared sequence encoder, a Boundary-aware Tripartite Cross-Attention module, and phenotype-specific readouts (**Fig. 1b**). Specifically, a shared bidirectional Mamba^15^ backbone encodes each transcript region, retaining nucleotide-level representations of both UTRs while compressing the CDS into a set of summary tokens. This asymmetric representation preserves fine-grained sequence information within the UTRs while maintaining a computationally tractable representation of the coding context. We further developed a Boundary-aware Tripartite Cross-Attention module that combines gated cross-attention among the 5′UTR, CDS, and 3′UTR with local attention around translation initiation and termination sites. This design enables UTR-CoMap to model both long-range inter-region dependencies and boundary-proximal sequence features. Following regional pooling, the CDS and 3′UTR representations are fused into a context vector and combined with the 5′UTR representation for downstream prediction.

During joint training, TE and MRL share a dedicated translation branch while retaining separate output heads to accommodate their distinct experimental definitions, whereas HL is predicted through a parallel stability branch. Losses are computed exclusively for observed labels, using source-standardized measurements for endogenous TE and HL, a regression objective for synthetic MRL, and within-experiment pairwise ranking constraints for bacterial HL. At inference stage, UTR-CoMap requires only transcript sequences as input and generates relative TE, MRL, and HL scores without explicit cellular context information.

UTR-CoMap provides a basis for evaluating the contributions of multi-task learning and data-source integration, as well as the transferability of learned sequence representations to experimental contexts.

### Joint learning improves translation and stability prediction

We first examined the association between TE and HL in endogenous transcripts using measurements standardized by source and aggregated over cellular contexts with available observations. Among transcripts with measurements for both phenotypes, TE and HL were positively correlated in humans (Spearman’s ρ = 0.386, Pearson’s r = 0.376; n = 998; **Fig. 2a**), with a weaker association in mice (ρ = 0.288, r = 0.245; n = 1,079; **Fig. 2d**). These modest positive correlations raise the possibility that translation and stability share some regulatory determinants while retaining distinct patterns of regulation.

**Fig. 2.**
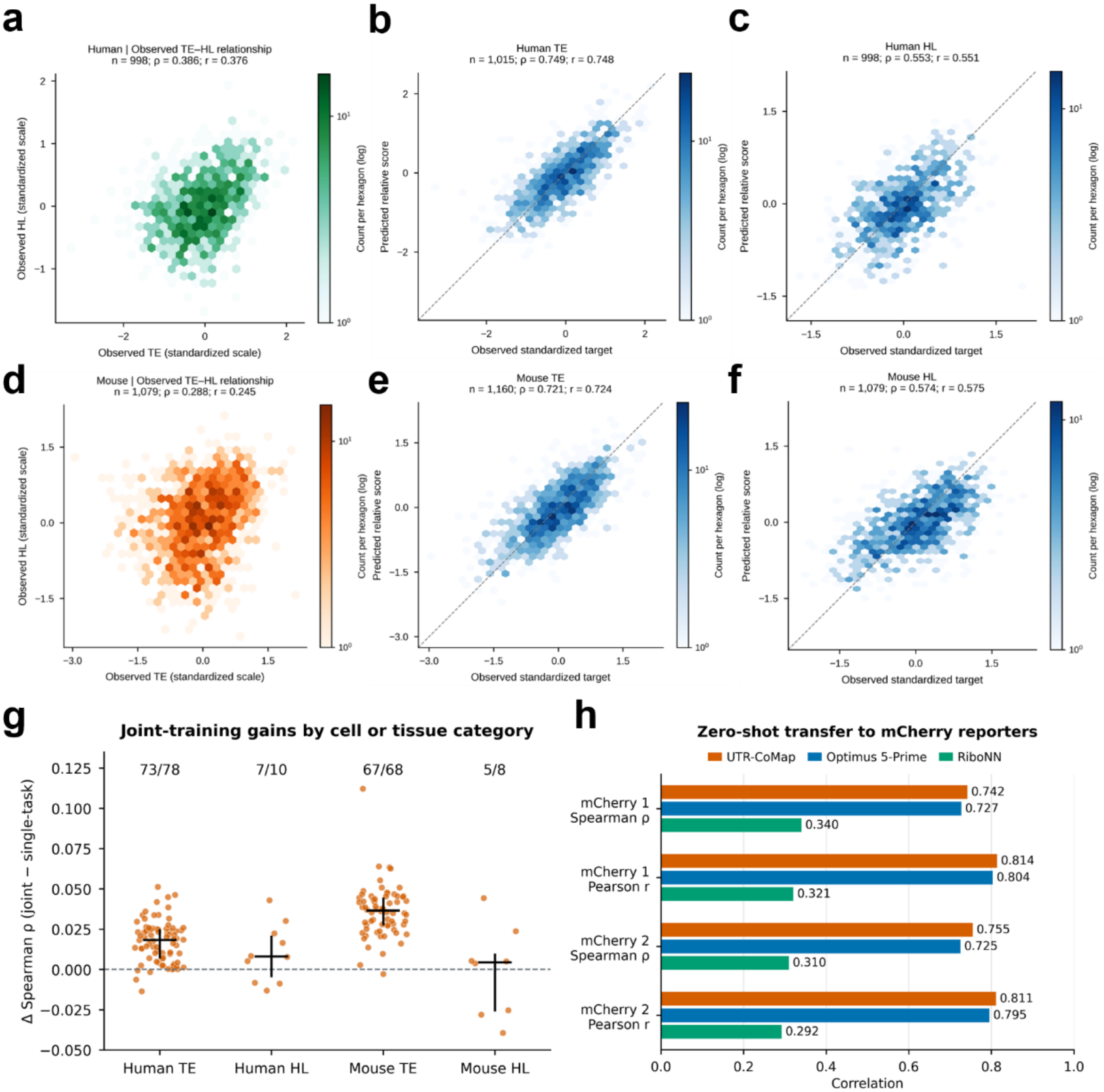
Prediction performance, joint-training gains and cross-reporter transfer of UTR-CoMap. **a,** Association between observed translation efficiency (TE) and half-life (HL) in human transcripts. **b,c,** Predicted versus observed TE (b) and HL (c) in held-out human transcripts. **d,** Association between observed TE and HL in mouse transcripts. **e,f,** Predicted versus observed TE (e) and HL (f) in held-out mouse transcripts. In **a–f**, observed targets were standardized by source and aggregated across available cellular contexts. Hexagon colors indicate record counts on a logarithmic scale. Sample sizes (n), Spearman’s ρ and Pearson’s r are shown; dashed lines in b,c,e,f indicate identity. **g,** Differences in Spearman correlation between joint and single-task training in cell and tissue categories. Each point represents one category; positive values indicate improvement with joint training. Counts above each group indicate the number of improved categories. **h,** Zero-shot prediction performance of UTR-CoMap, Optimus 5-Prime and RiboNN in two mCherry reporter libraries, measured by Spearman’s ρ and Pearson’s r.

On held-out endogenous transcripts, UTR-CoMap achieved correlations of ρ = 0.749 and r = 0.748 for human TE (n = 1,015; **Fig. 2b**) and ρ = 0.553 and r = 0.551 for human HL (n = 998; **Fig. 2c**). The corresponding correlations in mice were ρ = 0.721 and r = 0.724 for TE (n = 1,160; **Fig. 2e**) and ρ = 0.574 and r = 0.575 for HL (n = 1,079; **Fig. 2f**). In both species, predictions correlated more strongly with observed TE than with observed HL.

UTR-CoMap also accurately predicted MRL in held-out subsets of the four synthetic reporter libraries, with Spearman correlations ranging from 0.856 to 0.889. The two unmodified libraries yielded correlations of 0.889 and 0.873, followed by 0.875 for the designed library and 0.856 for the variable-length library (**Supplementary Fig. S1a–d**).

To distinguish the contributions of multi-task learning and data-source integration, we performed two complementary ablation analyses. First, we compared joint and single-task training for individual cell and tissue categories (**Fig. 2g**). For each phenotype, the same sequence-derived prediction was evaluated separately against observations from each cellular context. Joint training improved TE prediction in 94% (73 of 78) of human and 99% (67 of 68) of mouse categories. Improvements in HL prediction were less consistent but occurred in the majority of evaluated categories, including 7 of 10 in humans and 5 of 8 in mice.

We next assessed the contribution of synthetic supervision by comparing models trained exclusively on endogenous transcripts with those trained on both endogenous and synthetic sequences. Both configurations excluded bacterial auxiliary supervision (**Supplementary Fig. S1e**). Incorporating synthetic reporter data increased Spearman correlations for HL prediction from 0.512 to 0.566 in humans and from 0.536 to 0.575 in mice. By comparison, TE correlations changed only marginally, from 0.744 to 0.746 and from 0.708 to 0.710, respectively. These ablations revealed complementary benefits of the two learning strategies. Multi-task learning improved TE prediction in most evaluated cellular contexts, while synthetic supervision primarily enhanced endogenous HL prediction.

Finally, we evaluated zero-shot transfer from eGFP to two independent mCherry reporter libraries (**Fig. 2h**). UTR-CoMap achieved Spearman correlations of 0.742 and 0.755 and Pearson correlations of 0.814 and 0.811 in the two libraries, respectively. These values consistently exceeded those of Optimus 5-Prime, trained on synthetic reporter MRL measurements (ρ = 0.727 and 0.725; r = 0.804 and 0.795), with absolute improvements ranging from 0.010 to 0.030. RiboNN, trained to predict TE in endogenous transcripts, yielded substantially lower correlations in both libraries (ρ = 0.340 and 0.310; r = 0.321 and 0.292). These findings suggest that TE and MRL capture related but non-interchangeable aspects of translation, reinforcing the rationale for integrating complementary supervision through shared sequence representations while preserving phenotype-specific outputs.

Collectively, multi-task learning and synthetic supervision confer complementary benefits for TE and HL prediction, with UTR-CoMap retaining its predictive performance in previously unseen reporter backgrounds.

### UTR-CoMap representations transfer to external RNA constructs

To evaluate out-of-distribution transferability on independent experimental assays, we curated 233 full-length RNA constructs profiled via PERSIST-seq by Leppek et al., using ribosome load (RL) and intracellular mRNA HL as target phenotypes^7^. We defined two overlapping subsets with distinct sequence constraints (**Supplementary Fig. S2a**). The first comprised 49 constructs sharing a common CDS and 3′UTR, with sequence variation primarily confined to the 5′UTR. The second comprised 100 constructs sharing only the CDS, allowing variation in both UTRs. These settings reflect two design strategies available once an antigen-coding sequence has been selected, involving modification of the 5′UTR alone or both UTRs while preserving the CDS.

RL and intracellular HL showed little overall correlation among the 203 constructs with paired measurements (Spearman’s ρ = −0.016), whereas both the fixed-CDS–3′UTR and fixed-CDS subsets exhibited negative correlations (ρ = −0.555 and −0.377, respectively, **Supplementary Fig. S2b**). This pattern contrasted with the positive TE–HL associations observed in endogenous transcripts. These findings illustrate that greater ribosome loading does not necessarily coincide with greater RNA stability, underscoring the importance of jointly evaluating translation and stability within the intended transcript context.

We benchmarked UTR-CoMap against three representative models, including the general-purpose RNA foundation model Orthrus^16^, the endogenous TE predictor RiboNN^10^, and the synthetic MRL predictor Optimus 5-Prime^9^. For each model, we froze the encoder parameters and fitted ridge regression readouts to the target measurements using three repetitions of sequence-grouped nested cross-validation (**Methods**). Model performance was quantified as the mean of three Spearman correlations, each calculated from the complete set of out-of-fold (OOF) predictions for one repetition.

UTR-CoMap achieved the highest mean OOF Spearman correlation in all four evaluations (**Fig. 3a–d**). For RL prediction in the fixed-CDS–3′UTR subset, UTR-CoMap achieved a correlation of 0.628, compared with 0.529 for Orthrus, −0.146 for RiboNN, and −0.404 for Optimus 5-Prime (**Fig. 3a**). In the fixed-CDS subset, UTR-CoMap retained a positive correlation of 0.378, exceeding those of Orthrus (0.068), RiboNN (−0.009), and Optimus 5-Prime (−0.527; **Fig. 3b**).

**Fig. 3.**
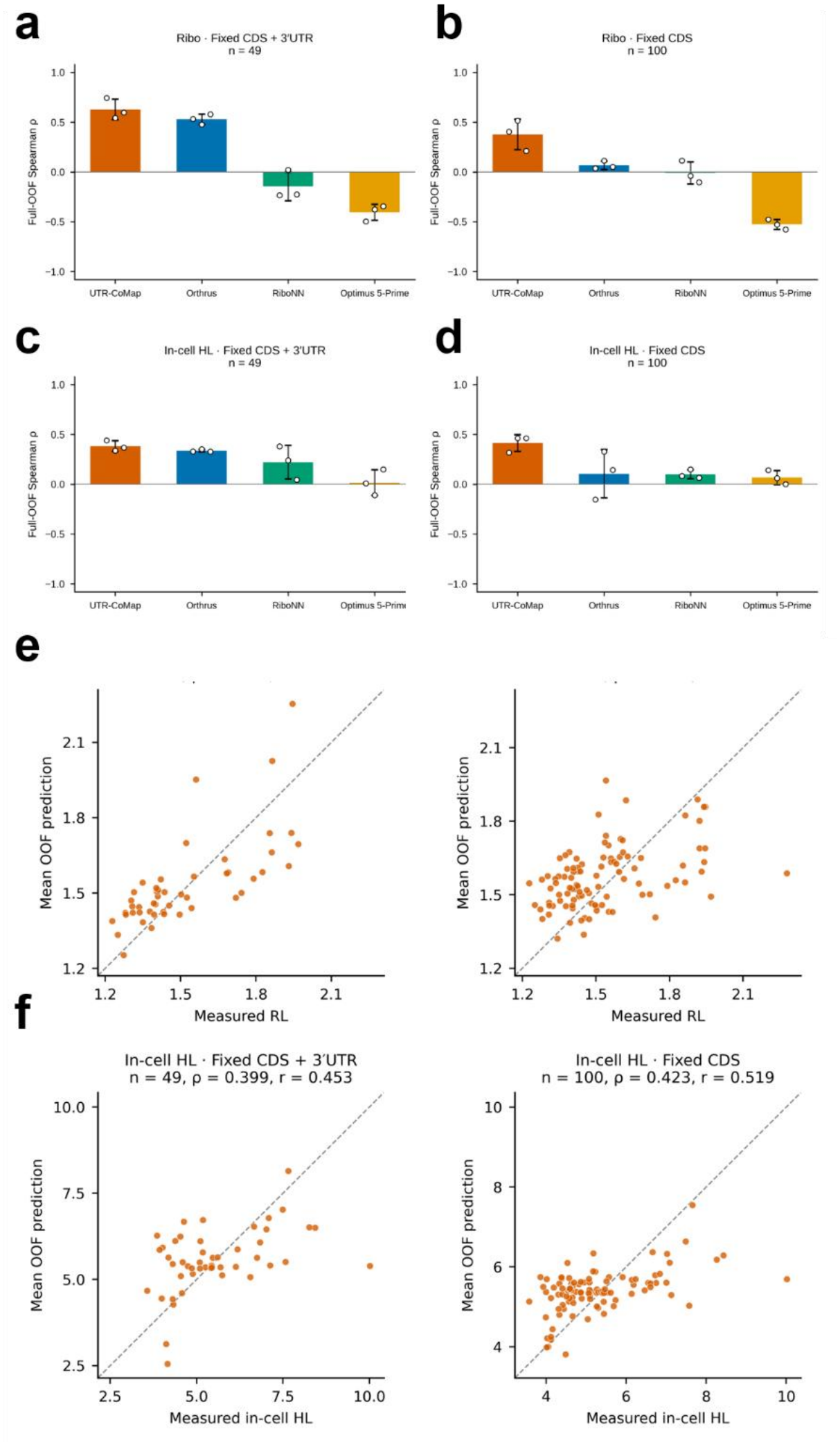
Transfer of UTR-CoMap representations to external RNA constructs. **a,b,** Ribosome load (RL) prediction by UTR-CoMap, Orthrus, RiboNN and Optimus 5-Prime in subsets with a fixed CDS and 3′UTR (a; n = 49) or a fixed CDS alone (b; n = 100). **c,d,** Intracellular half-life (HL) prediction in the corresponding subsets. Encoders were frozen, and ridge regression readouts were evaluated using sequence-grouped nested cross-validation. Bars indicate mean Spearman correlations from three repetitions; points indicate correlations calculated from complete out-of-fold (OOF) predictions for each repetition. **e,f,** UTR-CoMap predictions versus measured RL (e) and intracellular HL (f), with the fixed-CDS–3′UTR subset on the left and the fixed-CDS subset on the right. Each point represents one construct, with OOF predictions averaged over repetitions. Spearman’s ρ and Pearson’s r are shown.

Intracellular HL prediction showed the same model ranking. In the fixed-CDS–3′UTR subset, UTR-CoMap achieved a mean OOF correlation of 0.382, followed by Orthrus (0.337), RiboNN (0.222), and Optimus 5-Prime (0.016; **Fig. 3c**). The difference between UTR-CoMap and the comparator models was more pronounced in the fixed-CDS subset, with corresponding correlations of 0.415, 0.106, 0.100, and 0.068, respectively (**Fig. 3d**).

Averaging the OOF predictions for each construct over the three repetitions revealed distinct patterns of predictive performance between the two subsets. For RL, predictions correlated more strongly with experimental measurements when sequence variation was primarily confined to the 5′UTR (ρ = 0.770 versus 0.441; **Fig. 3e**). By comparison, intracellular HL prediction was slightly stronger in the subset allowing variation in both UTRs (ρ = 0.423 versus 0.399; **Fig. 3f**). This pattern is qualitatively consistent with established roles of 5′UTR sequences in regulating translation initiation and 3′UTR elements in controlling mRNA stability^9,17,18^. These observations highlight the potential of integrating both UTRs within the transcript context to capture complementary sequence information associated with translation and stability.

Together, these results confirm that frozen UTR-CoMap representations transfer effectively to external RNA constructs following lightweight readout adaptation, providing a reliable basis for evaluating single- and dual-UTR designs within a fixed antigen CDS background.

### 5′UTR generation and prioritization for mRNA vaccine design

Previous study has shown that 5′UTR sequence variation can influence both translation and mRNA stability through translation-dependent and translation-independent mechanisms^19^. Building on this biological rationale and the demonstrated transferability of UTR-CoMap, we developed a computational workflow that combines conditional 5′UTR generation with multi-context screening to prioritize candidates with high predicted translational activity while accounting for RNA stability within a given antigen-coding background (**Fig. 4a**). We extended the pretrained UTR-CoMap sequence encoder and Boundary-aware Tripartite Cross-Attention module to construct a conditional generator using discrete flow matching (DFM)^20^ along a masking path. With the target CDS and 3′UTR held fixed, the generator iteratively reconstructs the 5′UTR from a fully masked state conditioned on a target MRL profile. Crucially, sequence generation and candidate scoring were decoupled. The generator was fine-tuned on synthetic reporter MRL data, whereas candidate scoring relied on frozen UTR-CoMap representations calibrated against external construct measurements, without iterative feedback during generation. Following quality filtering, deduplication, and screening for exact matches to training sequences, we obtained 9,055 unique 5′UTR candidates (**Methods**).

**Fig. 4.**
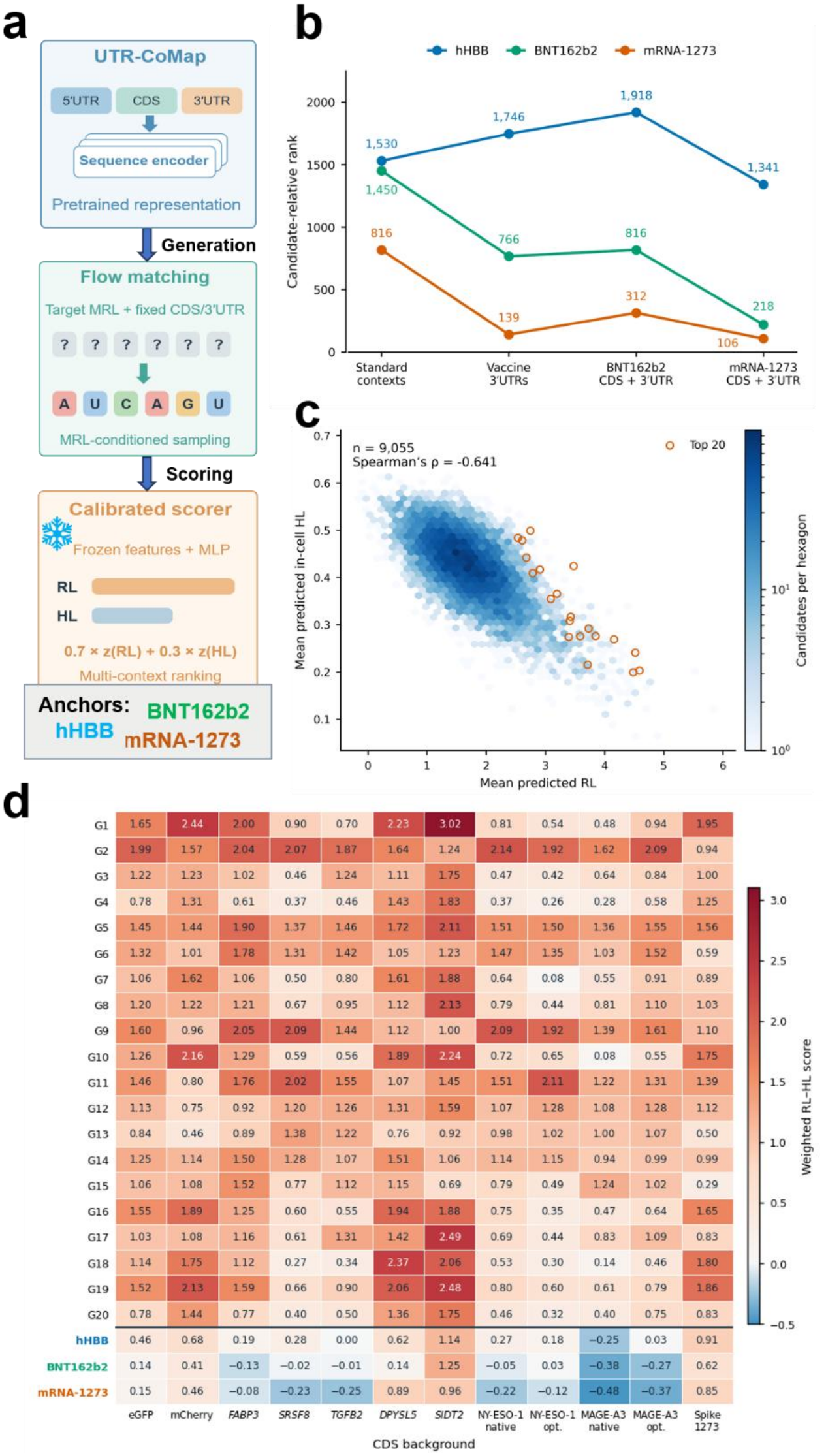
Conditional 5′UTR generation and multi-context prioritization for mRNA vaccine design. **a,** Overview of the UTR-CoMap-based design workflow integrating MRL-conditioned discrete flow matching, externally calibrated phenotype prediction and multi-context candidate scoring. **b,** Relative rankings of the hHBB, BNT162b2 and mRNA-1273 reference 5′UTRs under standard and vaccine-associated CDS–3′UTR background settings. The rank of each reference was defined as the number of generated candidates with a higher score plus one (*n* = 9,055 candidates). Lower ranks indicate higher relative scores. **c,** Joint distribution of predicted ribosome load (RL) and intracellular half-life (HL) averaged over 96 sequence contexts for 9,055 generated candidates. Blue hexagons indicate candidate density on a logarithmic scale, and orange circles highlight the top 20 candidates by aggregate score. Spearman’s ρ is indicated. **d,** Heatmap of weighted RL–HL scores for the top 20 candidates (G1–G20) and three reference 5′UTRs in 12 CDS backgrounds with a fixed 3′UTR. Scores were calculated by combining standardized RL and intracellular HL predictions with weights of 0.7 and 0.3, respectively. Candidates are ordered by aggregate rank. Nat., native coding sequence; opt., codon-optimized coding sequence.

We evaluated this candidate pool in 96 sequence backgrounds spanning 12 diverse CDSs and eight 3′UTR contexts. Within each background, calibrated RL and intracellular HL predictions were standardized and combined at a 0.7:0.3 ratio to prioritize translation while accounting for RNA stability. The aggregate ranking further incorporated penalties for ensemble uncertainty, variation in scores among backgrounds, and sequence liabilities.

To benchmark the scoring framework, we included three reference anchors in each evaluation setting, comprising the endogenous human β-globin (*hHBB*) 5′UTR and the 5′UTRs from the clinically deployed BNT162b2 and mRNA-1273 vaccines^10,21,22^. Based on aggregate scores over the 96 standard backgrounds, the *hHBB*, BNT162b2, and mRNA-1273 anchors ranked 1,530th, 1,450th, and 816th, respectively, placing all three within the top 17% of the candidate score distribution (**Fig. 4b**). Their relative rankings varied with the paired CDS and 3′UTR. When evaluated in their respective native vaccine backgrounds, the BNT162b2 and mRNA-1273 5′UTRs rose from 1,450th to 816th and from 816th to 106th, respectively. The preferential ranking of these established reference sequences provides indirect support for the scoring framework, while variation in their relative positions reflects UTR-CoMap’s ability to capture the context-dependent effects of the same 5′UTR on predicted mRNA performance.

We next examined the joint distribution of predicted RL and intracellular HL by averaging each phenotype over the 96 sequence contexts. Among the 9,055 generated candidates, predicted RL and intracellular HL were negatively correlated (Spearman’s ρ = −0.641; **Fig. 4c**), consistent in direction with the experimental associations observed in the external RNA construct subsets (**Supplementary Fig. S2b**). The 20 highest-ranked candidates exhibited relatively high predicted RL values but varied in predicted intracellular HL, reflecting the greater weight assigned to translation. These findings illustrate how the joint scoring framework accommodates the inverse relationship between predicted translation and stability, enabling candidate prioritization according to both expression-related properties.

We then investigated whether the favorable aggregate scores of the top 20 candidates were maintained in individual coding backgrounds. To simulate 5′UTR optimization following antigen CDS selection, we examined the top 20 candidates in each of the 12 coding backgrounds with a common 3′UTR. These backgrounds included the SARS-CoV-2 spike CDS, reporter genes, endogenous coding sequences, and both native and codon-optimized versions of the tumor antigens NY-ESO-1 and MAGE-A3^23^ (**Fig. 4d**). In 224 of the 240 candidate–CDS combinations (93.3%), the prioritized candidates achieved higher weighted scores than all three reference anchors in the corresponding background. These findings indicate that the predicted advantages of the prioritized 5′UTRs extend to diverse coding backgrounds, with the magnitude of these advantages depending on the paired CDS.

Together, these results illustrate how conditional sequence generation and multi-phenotype prediction can be integrated to prioritize 5′UTRs for specified antigen-coding sequences. By preserving the intended coding background during candidate evaluation, UTR-CoMap provides a computational basis for selecting mRNA vaccine constructs for subsequent experimental validation.

### Sequence composition and diversity of prioritized 5′UTRs

Having established the favorable predicted performance of the top 20 candidates in diverse coding backgrounds, we next investigated their nucleotide composition and sequence diversity. Visualization of the candidate and reference 5′UTRs revealed variation in sequence length and nucleotide arrangement, alongside recurring local sequence patterns (**Fig. 5a**). The top 20 comprised eight 50-nt, eight 60-nt, and four 78-nt sequences, representing all three lengths included in the generation workflow.

**Fig. 5.**
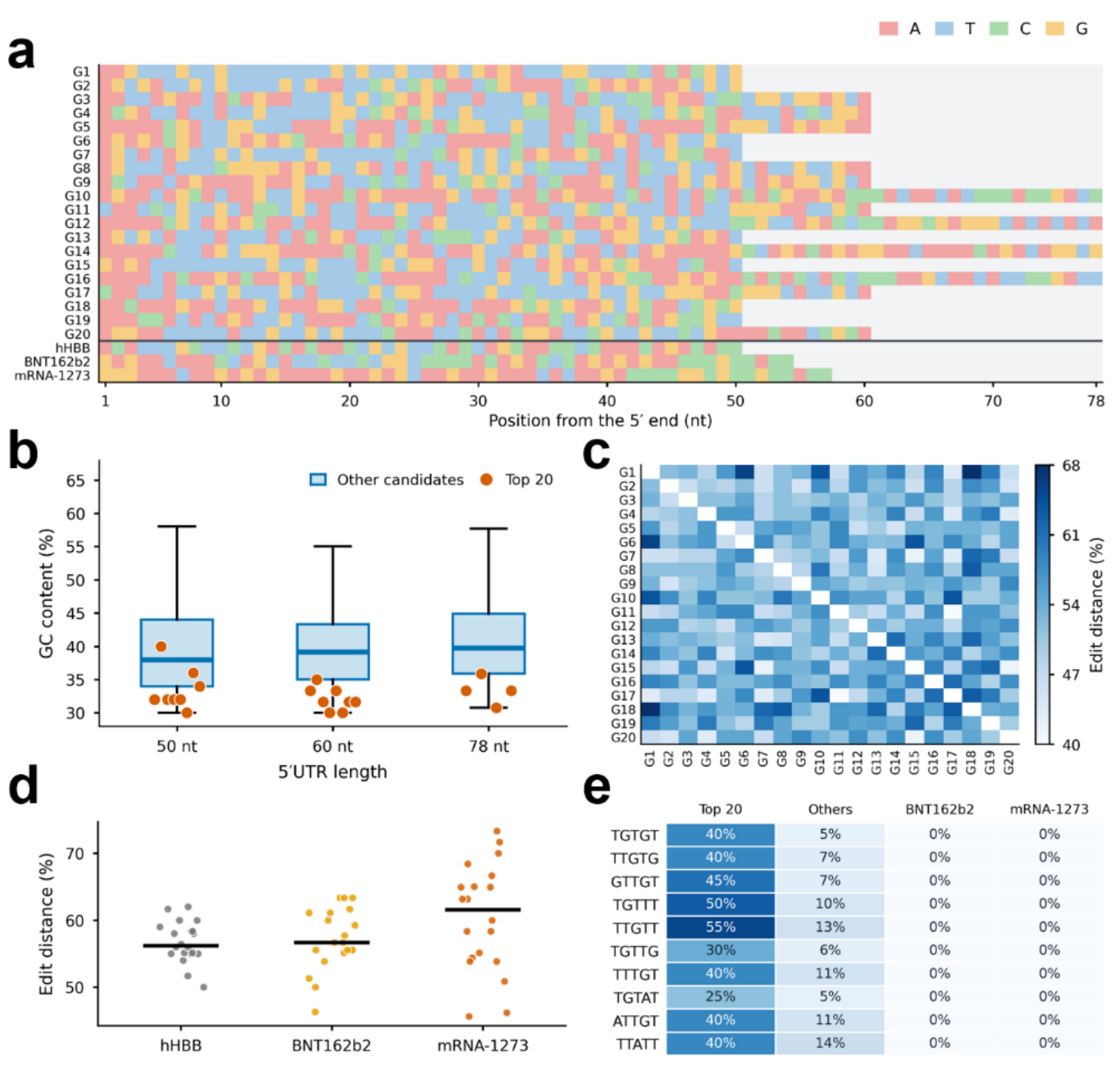
Sequence composition and diversity of prioritized 5′UTRs. **a,** Nucleotide composition of the top 20 generated 5′UTRs (G1–G20) and three reference 5′UTRs (hHBB, BNT162b2 and mRNA-1273). Candidates are ordered by aggregate rank. Colors indicate nucleotide identity, with T representing U in RNA. **b,** GC content of the top 20 candidates and the remaining 9,035 candidates stratified by sequence length (50, 60 and 78 nt). Orange dots represent individual prioritized candidates. Boxes indicate the interquartile range, center lines denote medians and whiskers extend to the most extreme values within 1.5 times the interquartile range. **c,** Pairwise normalized Levenshtein distances among the top 20 candidates. Distances are expressed as percentages of the longer sequence length. **d,** Normalized Levenshtein distances between the top 20 candidates and each reference 5′UTR. Each dot represents an individual candidate, and horizontal black lines indicate medians. **e,** Sequence-level prevalence of ten selected 5-mers in the top 20 candidates, the remaining 9,035 candidates and the BNT162b2 and mRNA-1273 reference 5′UTRs. Values indicate the percentage of sequences containing at least one occurrence of each 5-mer.

Stratification by sequence length revealed a consistent preference for lower GC content among high-scoring candidates (**Fig. 5b**). The median GC content of the top 20 was 32.00%, 31.67%, and 33.33% for sequences of 50, 60, and 78 nt, respectively, compared with 38.00%, 39.17%, and 39.74% in the corresponding groups drawn from the remaining 9,035 candidates. The difference of 6.0–7.5 percentage points in median GC content persisted in all three length categories, indicating a common compositional feature of the prioritized sequences.

Despite their similar GC content, the top 20 candidates retained considerable nucleotide sequence diversity. Normalized Levenshtein distances among the 190 sequence pairs ranged from 40.00% to 68.00%, with a median of 53.33% (**Fig. 5c**). Comparison with the three reference anchors yielded median normalized edit distances of 56.21%, 56.67%, and 61.58% for the hHBB, BNT162b2, and mRNA-1273 5′UTRs, respectively (**Fig. 5d**). The mRNA-1273 5′UTR, the highest-ranked reference anchor, showed the greatest variability in its distances to individual candidates, ranging from 45.61% to 73.33%. These findings suggest that high predicted performance is compatible with diverse 5′UTR sequences and does not require close sequence similarity to established vaccine UTRs.

At the local sequence level, we examined the prevalence of ten 5-mers identified through enrichment analysis. Each occurred in 25–55% of the top 20 candidates, compared with approximately 5–14% of the remaining 9,035 sequences. None was detected in either the BNT162b2 or mRNA-1273 reference 5′UTR (**Fig. 5e**). Prominent examples included the GU- and U-rich motifs TGTTT, TTGTT, and TTTGT, present in 50%, 55%, and 40% of the top 20 candidates, respectively (T denotes U in RNA). Independent high-throughput profiling of 5′UTRs using NaP-TRAP in zebrafish embryos also identified UUGUU (TTGTT) and UUUGU (TTTGT) as enriched in translationally active 5′UTRs and depleted in repressed sequences^24^. The recurrence of these experimentally associated motifs provides additional support for the biological plausibility of the local sequence patterns identified by UTR-CoMap.

Collectively, the prioritized 5′UTRs display a common preference for lower GC content and recurring local sequence patterns despite substantial variation in their overall nucleotide sequences. These findings suggest that UTR-CoMap identifies diverse candidate sequences sharing compositional features associated with favorable model predictions, some of which coincide with previously reported translation-associated motifs.

## DISCUSSION

Effective mRNA design requires balancing translation and transcript stability within the intended coding context^7,8^. UTR-CoMap addresses this challenge by integrating the biological diversity of endogenous transcripts with the extensive sequence variation captured by synthetic reporter libraries. Through shared sequence representations and phenotype-specific readouts, this framework connects heterogeneous experimental measurements with context-aware UTR prediction and design.

A central finding of this study is the asymmetric contribution of multi-task learning and data-source integration. Joint training broadly improved endogenous TE prediction, whereas incorporating synthetic reporter data primarily enhanced HL prediction, even though these libraries provided only MRL measurements. This regulatory interplay may allow translation-related supervision to capture sequence features that are also informative for transcript stability. This finding demonstrates that the predictive value of experimental datasets can extend beyond their directly measured phenotypes.

Evaluating UTR variants within a fixed coding background is particularly relevant to mRNA vaccine design, where transcript properties can be optimized while preserving the encoded antigen. The two PERSIST-seq subsets approximate this setting by allowing variation in the 5′UTR alone or in both UTRs^7^. The predictive gains observed in both settings suggest that UTR-CoMap learns transferable sequence features that remain informative when variation is confined to non-coding regions. The inverse association between RL and intracellular HL further illustrates that greater ribosome loading does not necessarily imply greater transcript stability. These findings support the joint evaluation of translation and stability when selecting UTRs to modulate the magnitude and duration of antigen expression.

The conditional generation workflow further demonstrates the potential of UTR-CoMap for mRNA vaccine design. The high rankings of established reference 5′UTRs, including those from the BNT162b2 and mRNA-1273 vaccines, provide indirect support for the validity of the candidate scoring framework. Both vaccine references ranked higher in their corresponding transcript backgrounds, suggesting that UTR-CoMap captures context-dependent differences in predicted 5′UTR performance. Even for the same encoded antigen, predicted scores differed between native and codon-optimized versions of NY-ESO-1 and MAGE-A3 (**Fig. 4d**), underscoring that synonymous variation in the CDS may influence 5′UTR-associated predictions. These observations raise the possibility that CDS optimization and UTR selection are interdependent, with potential implications for personalized mRNA vaccine design.

The prioritized candidates shared a preference for lower GC content while retaining substantial sequence diversity. Their broad range of sequence distances from established vaccine references indicates that favorable predicted scores can arise from distinct sequence configurations. Two recurring U-rich motifs, UUGUU and UUUGU, were also enriched in translationally active 5′UTRs in an independent high-throughput reporter study^24^. This concordance lends biological plausibility to the sequence preferences identified by UTR-CoMap. Further experimental investigation could clarify whether these motifs contribute independently to translation or reflect broader nucleotide composition preferences.

Overall, UTR-CoMap integrates endogenous and synthetic data with joint modeling of translation and stability to guide context-aware 5′UTR design. By narrowing the vast sequence space and prioritizing candidates for experimental validation, the framework could reduce the time and cost of experimental screening, offering a scalable approach to rational mRNA vaccine design.

## METHODS

### Data collection and preprocessing

We integrated natural transcripts, synthetic reporter libraries and auxiliary bacterial half-life measurements. After quality control, the natural dataset contained 10,348 human and 10,869 mouse transcript records with annotated 5′ untranslated regions (5′UTRs), coding sequences (CDSs) and 3′UTRs. Available translation efficiency (TE) and half-life (HL) measurements were retained separately by study and cellular context^10,11^. Missing labels were explicitly masked.

The synthetic dataset comprised 722,065 records from four eGFP reporter libraries: two unmodified libraries, one designed-sequence library and one variable-length library^9^. Mean ribosome load (MRL) provided translation-related supervision. Fixed upstream sequences, the complete reporter CDS and the corresponding downstream sequences were reconstructed to represent each experimental construct. Records with fewer than 100 reads were excluded.

An additional 48,598 bacterial half-life records provided auxiliary stability supervision^14^. These records were filtered using DNA and initial RNA read counts of at least 100 and a decay-fit coefficient of determination greater than 0.75. Construct-specific barcode positions were masked. Bacterial measurements were used for within-experiment ranking rather than combined with mammalian HL measurements on a common numerical scale. Data sources and source-specific processing rules are provided in **Supplementary Table 1**.

### Dataset partitioning and normalization

To minimize sequence leakage between data partitions, we grouped related records before splitting. Grouping criteria included identical 5’UTR sequences, shared gene identifiers or gene symbols, parental sequence relationships, common variant loci, shared design trajectories and identical 25-nt suffixes. We additionally screened source sequences against the external PERSIST-seq constructs for at least 90% nucleotide identity between equal-length 5’UTR regions. Records linked by these criteria were assigned to the same connected component.

Source records belonging to components containing external constructs were excluded from both training and validation, resulting in the removal of 22 endogenous transcript records and 75 synthetic reporter records. The remaining groups were partitioned into training and validation sets at a target ratio of 80:20. The endogenous dataset comprised 17,035 training and 4,160 validation records, the synthetic dataset comprised 577,538 training and 144,452 validation records, and the bacterial dataset comprised 38,682 training and 9,916 validation records.

Label standardization parameters were estimated exclusively from the training partition for each measurement target or reporter library and subsequently applied to the corresponding validation data. Missing observations remained masked throughout preprocessing and training.Two independently curated mCherry reporter libraries were reserved for cross-reporter evaluation and excluded from source-model training and checkpoint selection.

### UTR-CoMap architecture

#### Sequence encoding

UTR-CoMap used a shared six-layer bidirectional Mamba encoder to process the full sequence of each transcript region (**Fig. 1b**). The encoder combined nucleotide and region embeddings with positional features and used a hidden dimension of 192, a state dimension of 16 and a dropout rate of 0.1.

### Boundary-aware Tripartite Cross-Attention

Adaptive average pooling produced 64 coding sequence (CDS) summary tokens. Both UTRs retained nucleotide-level representations. In each of two interaction rounds, we also pooled each UTR into 32 summary tokens. Each region attended to the concatenated summaries of the other two regions through four-head cross-attention.

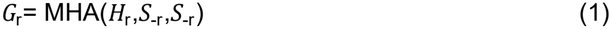

Here, *r* indexes the 5′UTR, CDS or 3′UTR. *H*_r_ denotes the current regional representation, and *S*_-r_ contains the summaries of the other two regions. MHA denotes multi-head attention with separate layer normalization of the query and key–value inputs.

In parallel, the last 128 nucleotides of the 5′UTR attended to the first 128 nucleotides of the CDS, and the first 128 nucleotides of the 3′UTR attended to the last 128 nucleotides of the CDS. Shorter regions used all available positions. For each local attention head, we computed

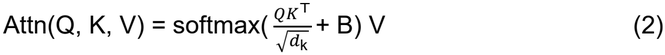

Q, *K* and *V* are the projected queries, keys and values, and *d*_k_ is the key dimension per head. The learned head-specific bias *B* used logarithmic bins for the sum of the distances of the query and key from their shared boundary. Padding positions were masked.

All regions were updated synchronously from the previous round using channel-wise sigmoid gates and residual connections. For clarity, round indices on the right-hand side are omitted.

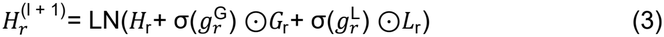

*G*_r_ and *L*_r_ denote global and local updates. The local term applies only to UTR positions within the boundary windows and is omitted for the CDS. LN denotes layer normalization, σ the sigmoid function and ⊙ element-wise multiplication.

### Phenotype-specific readouts

We applied masked mean pooling to each region and fused the pooled CDS and 3′UTR vectors into a context vector. Each feature branch used the 5′UTR vector, the context vector and their element-wise product. TE and MRL shared a translation branch with separate output heads. A stability branch predicted HL. Cell identities were used only to organize observations. At inference, each sequence received one score per phenotype.

### Joint training

Only observed labels contributed to the loss. We standardized endogenous TE and HL measurements by source using training data and applied Huber loss (threshold 1). For each transcript and phenotype, we averaged losses first within and then across observed cellular contexts. We weighted each transcript by its record weight multiplied by the fraction of contexts with observations. A separate regression head predicted synthetic MRL using record-weighted Huber loss.

For bacterial HL, we used a weighted pairwise logistic loss to compare records within each experiment.

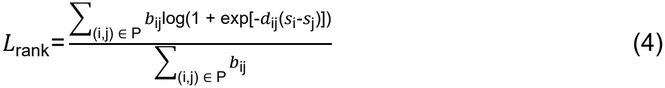

P contains all unordered pairs of records from distinct sequence groups with unequal observed HL values in the same microbatch. The predicted stability score is *s*_i_, *d*_ij_ is the sign of the measured HL difference *y*_i_−*y*_j_, and *b*_ij_ is the geometric mean of the two record weights.

We averaged the losses of tasks with valid observations in each microbatch. The full model used the following source weights.

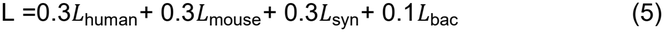

Each source term averages microbatch losses in proportion to microbatch size, accounting for the sampling budget of each source. The bacterial term uses the ranking loss in **Eq. (1)**. We divided the synthetic loss weight among the four reporter libraries in proportion to the square root of their respective training-set sizes.

The model was trained for 22,380 optimizer updates using AdamW, with a learning rate of 3 × 10⁻⁴, weight decay of 0.01, 500 warm-up steps and cosine learning-rate decay. Gradients were accumulated over eight batches and clipped to a norm of 1. An exponential moving average of model parameters was maintained with a decay of 0.999. The final averaged checkpoint was used for the primary analyses.

### Source-domain evaluation and ablations

Predictive performance was quantified using Spearman’s rank correlation (ρ) and Pearson’s correlation (r). For aggregate natural-transcript evaluations, source-standardized measurements were averaged first within each cellular context and then across available contexts, requiring observations from at least three contexts per phenotype. Cell-wise evaluations compared the same sequence-derived prediction with observations from each cellular context separately. MRL prediction was evaluated on 2,048 held-out records from each of the four eGFP reporter libraries.

To assess the contribution of multitask learning, we compared jointly trained and single-task models in cellular and tissue contexts. Prediction gains were defined as *Δρ = ρ_joint − ρ_single*, with positive values indicating improved performance under joint training. To assess data-source integration, we compared models trained on natural data alone with those trained on both natural and synthetic data, using matched initialization and natural-data sampling budgets. Both configurations excluded bacterial auxiliary supervision.

Zero-shot transfer was evaluated on two held-out mCherry reporter libraries comprising 78,170 observations. UTR-CoMap predictions were obtained directly from the pretrained MRL output head using the corresponding mCherry CDS and 3′UTR sequences, without target-label training, calibration or checkpoint selection. Optimus 5-Prime and RiboNN were evaluated on the corresponding records. Spearman and Pearson correlations between model predictions and measured MRL were calculated separately for each library.

### Transfer to external RNA constructs

We curated 233 RNA construct records from the PERSIST-seq study by Leppek et al. and evaluated ribosome load (RL) and intracellular HL. Two overlapping subsets were considered: 49 constructs sharing a CDS and 3′UTR, and 100 constructs sharing a CDS. These subsets respectively restrict variation primarily to the 5′UTR or permit variation in both UTRs.

UTR-CoMap, Orthrus, RiboNN and Optimus 5-Prime were compared using frozen representations and ridge-regression readouts. Evaluation used sequence-grouped nested cross-validation with three outer folds, three inner folds and three repetitions. Ridge penalties were selected from {0.1, 1, 10, 100, 1,000} by inner-validation mean squared error. Feature standardization and readout fitting were restricted to the corresponding training folds. Records lacking the target measurement were excluded from that task.

For each repetition, predictions from all outer test folds were combined into a complete out-of-fold (OOF) prediction vector. The primary comparison metric was the mean of the three complete OOF Spearman correlations. Scatter plots instead used each construct’s OOF predictions averaged over repetitions; correlations calculated from these averaged predictions were reported separately.

### Conditional sequence generation

We initialized the generator with pretrained UTR-CoMap weights for the sequence encoder, coding-segment module and cross-region interaction layers. These parameters remained trainable alongside the time, library and target-value embeddings and a nucleotide reconstruction head. We trained the generator on synthetic reporter measurements of MRL using discrete flow matching with a linear masking path.

For each sequence *i*, we sampled a time *t*_i_ uniformly from [0, 1). At each valid position *j* in the variable region, the corrupted nucleotide followed the distribution.

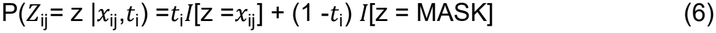

Here, *x*_ij_ is the original nucleotide, *Z*_ij_ is the corrupted token and *I* denotes the indicator function. Fixed context and padding were excluded from masking.

We computed cross-entropy only at masked positions, normalized each sequence loss by the full length of its valid variable region and took a weighted mean over the microbatch.

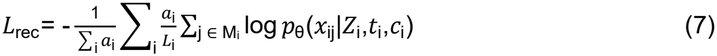

Here, *a*_i_ is the record weight, *L*_i_ is the number of valid variable positions, *M*_i_ is the set of masked positions and *Z*_i_ is the corrupted sequence. The conditioning information *c*_i_ included the fixed sequence context, library identity and target MRL. We dropped the MRL condition with probability 0.15 while retaining the library and sequence context. We selected the checkpoint with the lowest macro-average validation denoising loss.

During sampling, we applied classifier-free guidance to the nucleotide logits before softmax.

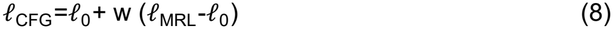

Subscripts 0 and MRL indicate the absence and presence of the MRL condition, respectively. The parameter w denotes the guidance strength. Starting from a fully masked variable region, we progressively revealed nucleotides over 64 steps while keeping the CDS and 3′UTR fixed. Revealed nucleotides remained unchanged.

We sampled 32 sequences for each combination of eight CDS backgrounds paired with a common 3′UTR, four libraries, three lengths (50, 60 and 78 nt), two standardized MRL targets (1.5 and 2.0) and two guidance strengths (1.0 and 1.5). The 12,288 initial sequences underwent sequence repair, quality filtering, deduplication and exact-match screening against a training-reference subset. The final pool comprised 9,055 unique flow-generated 5′UTRs.

### Candidate scoring and multi-context prioritization

We scored candidates using frozen UTR-CoMap representations and readout models fitted to external RNA construct measurements. Generation and scoring were separate stages. Calibrated scores did not guide iterative sequence optimization during sampling.

Candidates were evaluated in 96 contexts formed by 12 CDSs and eight 3′UTR background entries. Within each context, calibrated RL and intracellular HL scores were standardized over a common pool containing generated candidates and the hHBB, BNT162b2 and mRNA-1273 reference 5′UTRs. The two standardized scores were combined with weights of 0.7 and 0.3, respectively.

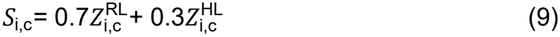

The superscripts indicate the phenotype used to calculate each z-score. We ranked candidates in descending order of the composite score *F*_i_.

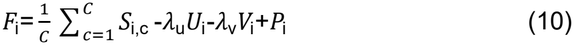

Here, *C* is the number of context entries, *U*_i_ measures ensemble disagreement, *V*_i_ is the difference between the maximum and minimum weighted scores across contexts, and *P*_i_ is a sequence-dependent adjustment.

For each reference 5′UTR, we counted the generated candidates with a strictly higher composite score under the same background setting. We divided this count by 9,055 to obtain the exceedance fraction and added one to the count to obtain the candidate-relative rank.

The 20 selected flow-generated candidates were additionally visualized in all 12 CDS backgrounds while holding the 3′UTR background, designated u3lib_3, constant. The heatmap displays calibrated RL–HL scores weighted at 0.7:0.3. The sequence and provenance of each background are provided in **Supplementary Data 1**.

### Sequence composition analysis

To characterize local sequence patterns among the 20 highest-ranked candidates, we performed k-mer enrichment analysis using 200 length-matched controls randomly sampled without replacement from the remaining generated candidates. All possible 4–6-mers were evaluated using one-sided Fisher’s exact tests, followed by Benjamini–Hochberg correction for multiple testing. Each k-mer was counted once per sequence, irrespective of repeated occurrences.

The ten 5-mers with the lowest nominal *P* values were selected for visualization. Their sequence-level frequencies were compared descriptively between the top 20 candidates and the remaining 9,035 candidates, and their presence was assessed individually in the BNT162b2 and mRNA-1273 reference 5′UTRs.

We further quantified 5′-proximal purine content as the fraction of adenine and guanine nucleotides within the first 10 nucleotides of each 5′UTR. Sequences were represented using DNA notation, with T corresponding to U in RNA.

## Data availability

Processed datasets, partition identifiers, evaluation predictions, candidate sequences and sequence backgrounds are available at https://github.com/Romance96/UTR-CoMap. Original datasets are available through the sources listed in **Supplementary Table 1**.

## Code availability

Code for preprocessing, training, evaluation, conditional generation and candidate scoring, together with the corresponding configurations and model checkpoints, is available at https://github.com/Romance96/UTR-CoMap.

