## Supplemental materials for "UTR-CoMap: context-aware joint modeling of translation and stability for rational mRNA design"

*Correspondence: sushuquan@suat-sz.edu.cn; nshao@um.edu.mo; panyi@suat-sz.edu.cn; lijinyan@suat-sz.edu.cn

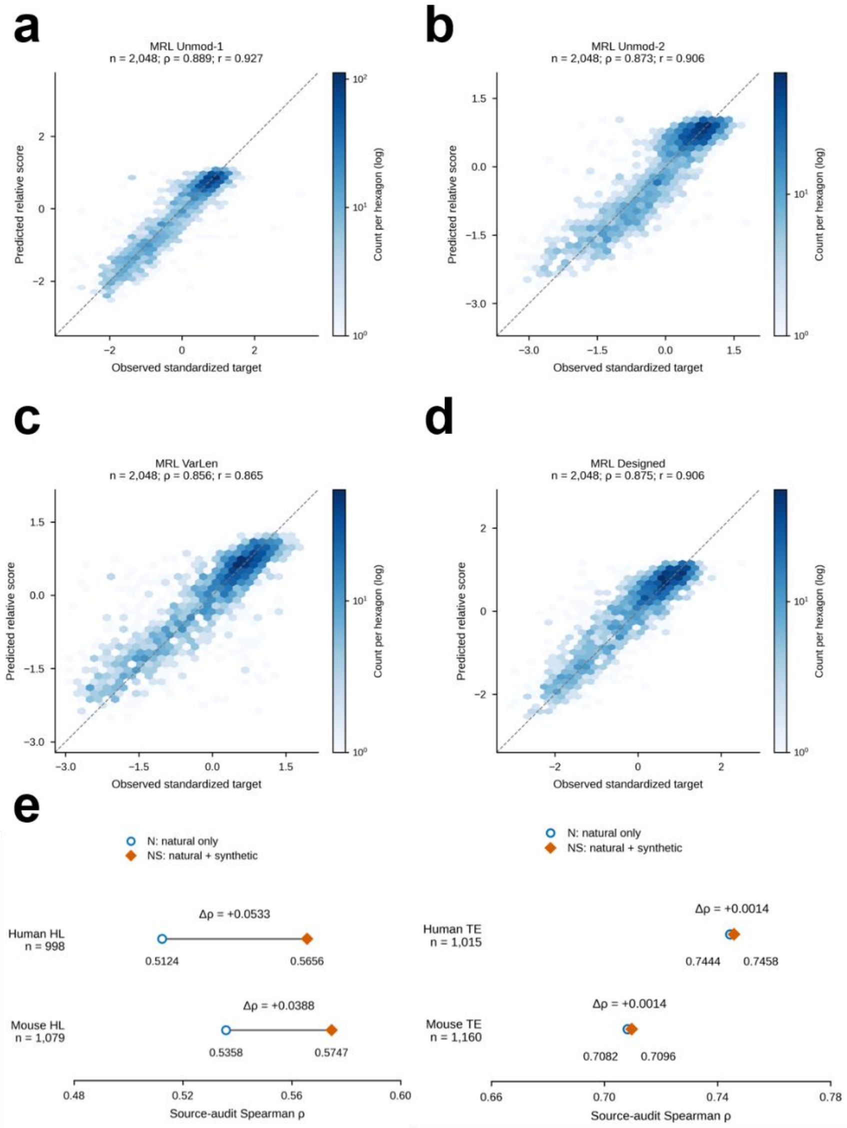


**Supplementary Fig. 1 Prediction of synthetic reporter ribosome loading and the contribution of synthetic supervision to endogenous phenotype prediction.**

**a–d,** Observed versus predicted mean ribosome load (MRL) for held-out sequences from four eGFP reporter libraries (n = 2,048 per library), including two unmodified libraries (a, b), a variable-length library (c) and a designed-sequence library (d). Colour intensity indicates the number of sequences per hexagonal bin on a logarithmic scale. Dashed lines indicate the identity line. Spearman’s ρ and Pearson’s r are reported for each library. **e,** Comparison of mRNA half-life (HL, left) and translation efficiency (TE, right) prediction in human and mouse transcripts between models trained on natural data alone (blue circles) and combined natural and synthetic data (orange diamonds).Connecting lines indicate paired comparisons, and Δρ denotes the change in Spearman correlation following the addition of synthetic supervision. Sample sizes are indicated for each evaluation.

**a**

| Subset | Constructs | 5′ UTRs | CDSs | 3′ UTRs |
| --- | --- | --- | --- | --- |
| Published dataset | 233 | 71 | 117 | 23 |
| Fixed CDS+3′ UTR | 49 | 49 | 1 | 1 |
| Fixed CDS | 100 | 51 | 1 | 21 |

**b**

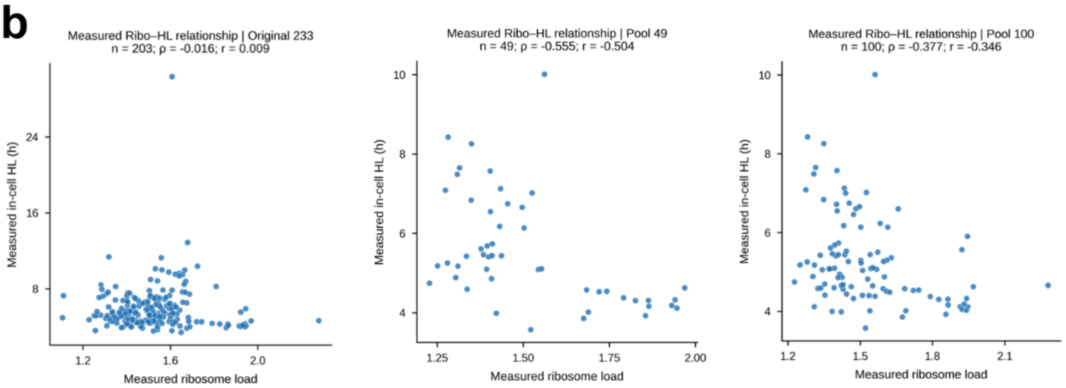



**Supplementary Fig. 2 Sequence-context constraints and phenotypic associations in external RNA constructs.**

**a,** Schematic illustration of the two overlapping evaluation subsets derived from 233 RNA constructs profiled by PERSIST-seq. The fixed-CDS–3′UTR subset (n = 49) primarily captures 5′UTR variation, whereas the fixed-CDS subset (n = 100) permits variation in both UTRs. **b,** Relationships between experimentally measured ribosome load (RL) and intracellular mRNA half-life (HL) in the original dataset (left), the fixed-CDS–3′UTR subset (middle) and the fixed-CDS subset (right). Only constructs with valid measurements for both phenotypes were included (n = 203, 49 and 100, respectively). Each point represents an individual RNA construct. Spearman’s ρ and Pearson’s r are indicated above each plot.
